# AGPAT3 Deficiency Accelerates Carbon Tetrachloride-Induced Acute Liver Injury and Attenuates CHOP Induction in Mice

**DOI:** 10.64898/2026.12.13.772127

**Authors:** Yoshiko Iizuka, Yoshifumi Kurosaki, Shu Yasuda, Toshihide Matsumoto, Hirotaka Imai, Fumiaki Kojima

**Affiliations:** Department of Health Science, School of Allied Health Sciences, Kitasato University; Research Facility of Regenerative Medicine and Cell Design, School of Allied Health Sciences, Kitasato University, Kanagawa, Japan; Department of Molecular Medical Biology, Kitasato University Graduate School of Medical Sciences, Kanagawa, Japan; Department of Hygienic Chemistry and Medical Research Laboratories, School of Pharmaceutical Sciences, Kitasato University, Tokyo, Japan; Department of Pathology, School of Allied Health Sciences, Kitasato University, Kanagawa, Japan; Department of Pharmacology, Kitasato University School of Allied Health Sciences Kanagawa, Japan

**Author notes:** Corresponding Authors: Yoshiko Iizuka, Contact for correspondence: Yoshiko Iizuka.

**Keywords:** AGPAT3, carbon tetrachloride, acute liver injury, docosahexaenoic acid, lipid peroxidation, CHOP

## Abstract

1-Acylglycerol-3-phosphate O-acyltransferase 3 (AGPAT3) contributes to the biosynthesis of phospholipids containing docosahexaenoic acid (DHA), a highly unsaturated fatty acid susceptible to lipid peroxidation. However, the impact of AGPAT3 deficiency on susceptibility to chemically induced liver injury remains unclear. Here, we investigated carbon tetrachloride (CCl_4_)-induced acute liver injury in wild-type (WT) and AGPAT3 knockout (KO) mice. AGPAT3 KO mice exhibited increased mortality and greater body weight loss following CCl_4_ administration. Serum alanine aminotransferase, aspartate aminotransferase, and lactate dehydrogenase levels increased earlier in AGPAT3 KO mice than in WT mice, accompanied by elevated bilirubin levels and reduced blood glucose concentrations. Hepatic lipid peroxidation, as assessed by 4-hydroxynonenal (4-HNE) accumulation, was enhanced in AGPAT3 KO mice. Furthermore, AGPAT3 KO mice exhibited increased numbers of TUNEL-positive cells, although marked differences in overall histological appearance were not evident on hematoxylin and eosin staining. Notably, despite exacerbated liver injury, the induction of CCAAT/enhancer-binding protein homologous protein (CHOP) was markedly attenuated at both the mRNA and protein levels in AGPAT3 KO mice. Attenuated CHOP induction was also observed in the kidney, accompanied by increased expression of the renal injury marker neutrophil gelatinase-associated lipocalin (NGAL). These findings suggest that AGPAT3 plays an important role in susceptibility to chemically induced tissue injury and the associated cellular stress responses, highlighting a dissociation between the severity of liver injury and CHOP induction in AGPAT3-deficient mice.

## Introduction

The liver plays a central role in the metabolism and detoxification of xenobiotics and is particularly susceptible to chemically induced injury. Carbon tetrachloride (CCl_4_) is a well-established hepatotoxic agent widely used to investigate the mechanisms underlying liver injury [1] [2]. CCl_4_ is metabolically activated primarily by cytochrome P450 2E1 (CYP2E1) [3], generating highly reactive free radicals that initiate lipid peroxidation and cause oxidative damage to cellular membranes, ultimately leading to hepatocellular injury and cell death [1] [4]. Although lipid peroxidation is recognized as a major mechanism underlying CCl_4_-induced hepatotoxicity, the factors that determine susceptibility to oxidative liver injury remain incompletely understood.

Phospholipids are major structural components of cellular membranes, and their fatty acid composition plays an important role in maintaining membrane properties and cellular functions [5] [6]. Polyunsaturated fatty acids (PUFAs) incorporated into membrane phospholipids are particularly susceptible to free radical-mediated lipid peroxidation, with susceptibility generally increasing with the degree of unsaturation [7] [8]. Lipid peroxidation generates oxidized phospholipids and reactive lipid-derived products that can disrupt membrane integrity and impair cellular functions. These findings suggest that the susceptibility of membrane phospholipids to lipid peroxidation may depend, at least in part, on their fatty acid composition.

The fatty acid composition of membrane phospholipids is regulated by enzymes involved in phospholipid biosynthesis and remodeling. 1-Acylglycerol-3-phosphate O-acyltransferase 3 (AGPAT3), also known as lysophosphatidic acid acyltransferase 3 (LPAAT3), catalyzes the acylation of lysophosphatidic acid to generate phosphatidic acid, an important intermediate in glycerophospholipid biosynthesis [9]. AGPAT3 plays an important role in the incorporation of docosahexaenoic acid (DHA), a highly unsaturated fatty acid, into phospholipids and contributes to the regulation of phospholipid fatty acid composition [10] [11] [12]. The liver is one of the organs enriched in DHA-containing phospholipids [13] [14]. Hishikawa et al. (2020) demonstrated that hepatic AGPAT3 deficiency markedly reduces DHA-containing phospholipids and induces compensatory changes in PUFA metabolism through SREBP1-mediated transcriptional regulation. These findings indicate that hepatic DHA-containing phospholipids play an important role in the regulation of PUFA metabolism and that AGPAT3 contributes to the maintenance of hepatic lipid homeostasis.

In addition to being targets of lipid peroxidation, membrane phospholipids play an important role in the regulation of endoplasmic reticulum (ER) homeostasis. Alterations in membrane lipid composition, particularly fatty acid saturation, can influence the activation of the unfolded protein response (UPR) [15]. CCAAT/enhancer-binding protein homologous protein (CHOP) is a stress-responsive transcription factor induced by ER stress and other cellular stress stimuli and is involved in the regulation of cell fate [16]. However, whether alterations in phospholipid fatty acid composition influence CHOP induction in response to CCl_4_ remains unclear.

Although AGPAT3 plays an important role in maintaining hepatic phospholipid fatty acid composition, the significance of this function in the hepatic response to oxidative injury remains poorly understood. Given that membrane phospholipids are major targets of free radical-mediated lipid peroxidation, alterations in phospholipid fatty acid composition associated with AGPAT3 deficiency may influence susceptibility to oxidative liver injury. To investigate this possibility, we examined the effects of AGPAT3 deficiency on CCl_4_-induced acute liver injury, with particular attention to lipid peroxidation and hepatic cellular stress responses, using AGPAT3 knockout (KO) mice.

## Materials and Methods

### Animals

All animal experiments were approved and performed in accordance with the guidelines of the Animal Research Committee of Kitasato University (approval numbers: 25-06). All experiments of gene recombination were approved by and performed in accordance with the guidelines of Kitasato University (approval numbers: 5845)

### KO mice and genotyping

AGPAT3 KO mice on a C57BL/6N background were generated by rederivation from cryopreserved embryos carrying the Agpat3tm1(EUCOMM) Wtsi allele, which were obtained from the European Conditional Mouse Mutagenesis Program (EUCOMM). Embryo rederivation was performed at the animal facility of the School of Medicine, Kitasato University, Japan. Mice carrying the same mutant allele were previously reported [10]. Genotyping was performed as previously described [10].

### CCl_4_-induced liver injury model

Male mice aged 8-12 weeks were intraperitoneally injected with CCl_4_ (50% [v/v] in olive oil) at a dose of 1.0 mL/kg body weight. Untreated mice were used as controls. Body weight was monitored throughout the study. Mice were euthanized at 5, 10, 18, 24, and 72 h after CCl_4_ administration. Isoflurane inhalation anesthesia was administered to minimize pain and distress. Under anesthesia, the animals were promptly euthanized by exsanguination, and tissues were subsequently collected, snap-frozen in liquid nitrogen, and stored at −80°C until analysis. Serum levels of aspartate aminotransferase (AST), alanine aminotransferase (ALT), lactate dehydrogenase (LDH), total bilirubin (T-BIL), direct bilirubin (D-BIL), indirect bilirubin (I-BIL), and glucose were measured by Oriental Yeast Co., Ltd. (Tokyo, Japan). Changes in body weight were calculated daily.

### Survival analysis

Survival curves were estimated using the Kaplan–Meier method. Differences between groups were assessed using the log-rank test.

### Histological analysis

Livers were immediately fixed in 4% paraformaldehyde. Paraffin embedding, preparation sections for hematoxylin and eosin (H&E) staining, and subsequent H&E staining were performed by KI Stainer (Kumamoto, Japan) according to standard protocols. Color images were obtained by BX51 fluorescence microscope (Olympus Corporation, Tokyo, Japan).

### Detection of apoptotic cells

For the detection of apoptotic cells in the liver, end-labeled by terminal deoxynucleotidyltransferase dUTP nick-end labeling (TUNEL) staining was used. Apoptotic cells on paraffin-embedded tissue sections were detected using the CoraLite® Plus 488 TUNEL Assay Apoptosis Detection Kit (Proteintech Group, Rosemont, IL, USA). Color images were obtained by BX51 fluorescence microscope (Olympus Corporation, Tokyo, Japan).

### Gene expression analysis

Total RNA was isolated using ReliaPrep (Promega, Madison, WI, USA). 1 µg of total RNA was used as a template for complementary DNA synthesis. ReverTra Ace (TOYOBO Tokyo, Japan) was used for reverse transcription. Gene expression levels were quantified using KOD SYBR qPCR Mix (TOYOBO, Tokyo, Japan) with the Applied Biosystems TM QuantStudio TM (Thermo Fisher Scientific Waltham, MA).

Relative mRNA expression levels were calculated using the 2^−ΔCt^ method, with β-actin mRNA as the internal reference gene. Primer sequences used for quantitative PCR were as follows (AGPAT3, forward 5’-ACCTATACCGCCGTATCAACTGC -3’ and reverse 5’-AGTCGATCTCGAAGTTGTGGTTG -3’; β-actin, forward 5′-GGCTGTATTCCCCTCCATCG-3’ and reverse 5’-CCAGTTGGTAACAATGCCATGT-3’; Ki67, forward 5’-GAGGAGAAACGCCAACCAAGAG-3’ and reverse 5’-TTTGTCCTCGGTGGCGTTATCC-3’; PCNA, forward 5’-GAACCTCACCAGCATGTCCA-3’ and reverse 5’-GGTCTCGGCATATACGTGCA-3’; NGAL, forward 5’-GCAGGTGGTACGTTGTGGG-3’ and reverse 5’-CTCTTGTAGCTCATAGATGGTGC-3’ ; CHOP, forward 5’-CTGGAAGCCTGGTATGAGGAT-3’ and reverse 5’-CAGGGTCAAGAGTAGTGAAGGT-3’ ; Hspa13 forward 5′-CCTCTTGGCGGGCTACTTGG-3’ and reverse 5’-CCTTCCTTTTCCTGTCCCGGG-3’ ; LDLR, forward 5’-TCCCTGGGAACAACTTCACC-3’ and reverse 5’-CACTCTTGTCGAAGCAGTCAG-3’).

### Protein sample preparation

Tissue samples were homogenized in RIPA buffer (100 mM Tris-HCl, pH 7.4, 300 mM sucrose) with a complete protease inhibitor mixture (Roche Applied Science, Basel, Switzerland). Tissue debris was removed by centrifugation at 13,000 x g for 5 min at 4 °C. Protein concentrations were quantified using the Takara BCA Protein Assay kit (Takara Bio Shiga, Japan), and bovine serum albumin was used as a standard.

### Western blotting

Proteins were separated by 10–20% SDS-PAGE and transferred onto PVDF membranes (GE Healthcare, Little Chalfont, UK). The membranes were blocked with blocking buffer (TOYOBO, Osaka, Japan) at room temperature for 30 min. The following primary antibodies were used: anti-CHOP antibody (Cell Signaling Technology, Danvers, MA, USA, Cat. No. 5554), anti-NGAL antibody (R&D Systems, Minneapolis, MN, USA, Cat. No. AF1857), anti-4-HNE antibody (clone HNEJ-2, Japan Institute for the Control of Aging, Shizuoka, Japan), HRP-conjugated rabbit polyclonal anti-β-actin antibody (MEDICAL & BIOLOGICAL LABORATORIES CO., LTD.(MBL), Nagoya, Japan, Cat. No. PM053-7; used for Fig. 3e), HRP-conjugated mouse monoclonal anti-β-actin antibody (MBL, Cat. No. M177-7; used for Figs. 4d, 6c, and 6d). The following secondary antibodies were used: anti-IgG (H+L chain) (Rabbit) pAb-HRP (MBL, Cat. No. 458), anti-IgG (H+L chain) (Mouse) pAb-HRP (MBL, Cat. No. 330), anti-IgG (H+L chain) (Goat) pAb-HRP (MBL, Cat. No. 546). Blue Star Protein Marker (Nippon Genetics Co., Ltd., Tokyo, Japan) was used as a molecular weight marker. Chemiluminescent signals were generated using Amersham ECL Prime Western Blotting Detection Reagent (Cytiva, Little Chalfont, UK) and detected using an Amersham ImageQuant 500 imaging system (Cytiva, Uppsala, Sweden).

### Measurement of serum IL-6

Serum interleukin-6 (IL-6) concentrations were measured using a LEGEND MAX™ Mouse IL-6 ELISA Kit (BioLegend, San Diego, CA, USA), according to the manufacturer’s instructions.

### Statistical analysis

Unpaired *t* tests were used to compare two groups. Multiple comparisons were performed using Bonferroni’s multiple comparison test following one- or two-way ANOVA, as appropriate. For the percentage of TUNEL-positive cells, nonparametric tests were used because of substantial interindividual variability and difficulty in assuming normality. Comparisons were performed using the Mann–Whitney U test or the Kruskal–Wallis test followed by Dunn’s multiple comparison test, as appropriate. All statistical analyses were performed using GraphPad Prism (GraphPad Software, Inc., La Jolla, CA).

## Results

### AGPAT3 KO mice exhibit increased susceptibility to CCl_4_-induced toxicity

To investigate whether AGPAT3 deficiency affects susceptibility to CCl_4_-induced acute liver injury, we compared survival rates between WT and AGPAT3 KO mice following CCl_4_ administration (Fig. 1a). While all WT mice survived until day 6, mortality in AGPAT3 KO mice began on day 3. Thereafter, the survival rate of AGPAT3 KO mice progressively declined and remained lower than that of WT mice throughout the observation period. Both WT and AGPAT3 KO mice exhibited body weight loss after administration. However, body weight continued to decrease in AGPAT3 KO mice through day 3, whereas WT mice showed a trend toward recovery by day 3 (Fig. 1b). To further investigate the inflammatory response, we measured serum levels of the pro-inflammatory cytokine IL-6 one day after administration. Serum IL-6 levels were significantly higher in AGPAT3 KO mice than in WT mice (Fig. 1c). Since tissue injury can induce compensatory cell proliferation, we also examined the hepatic mRNA expression levels of PCNA and Ki67 on days 1 and 3 after administration. PCNA and Ki67 mRNA were induced both in WT and AGPAT3 KO mice. The expression levels of both genes were significantly higher in AGPAT3 KO mice compared with WT mice on day 3 after administration (Fig. 1d, 1e).

**Fig. 1.**
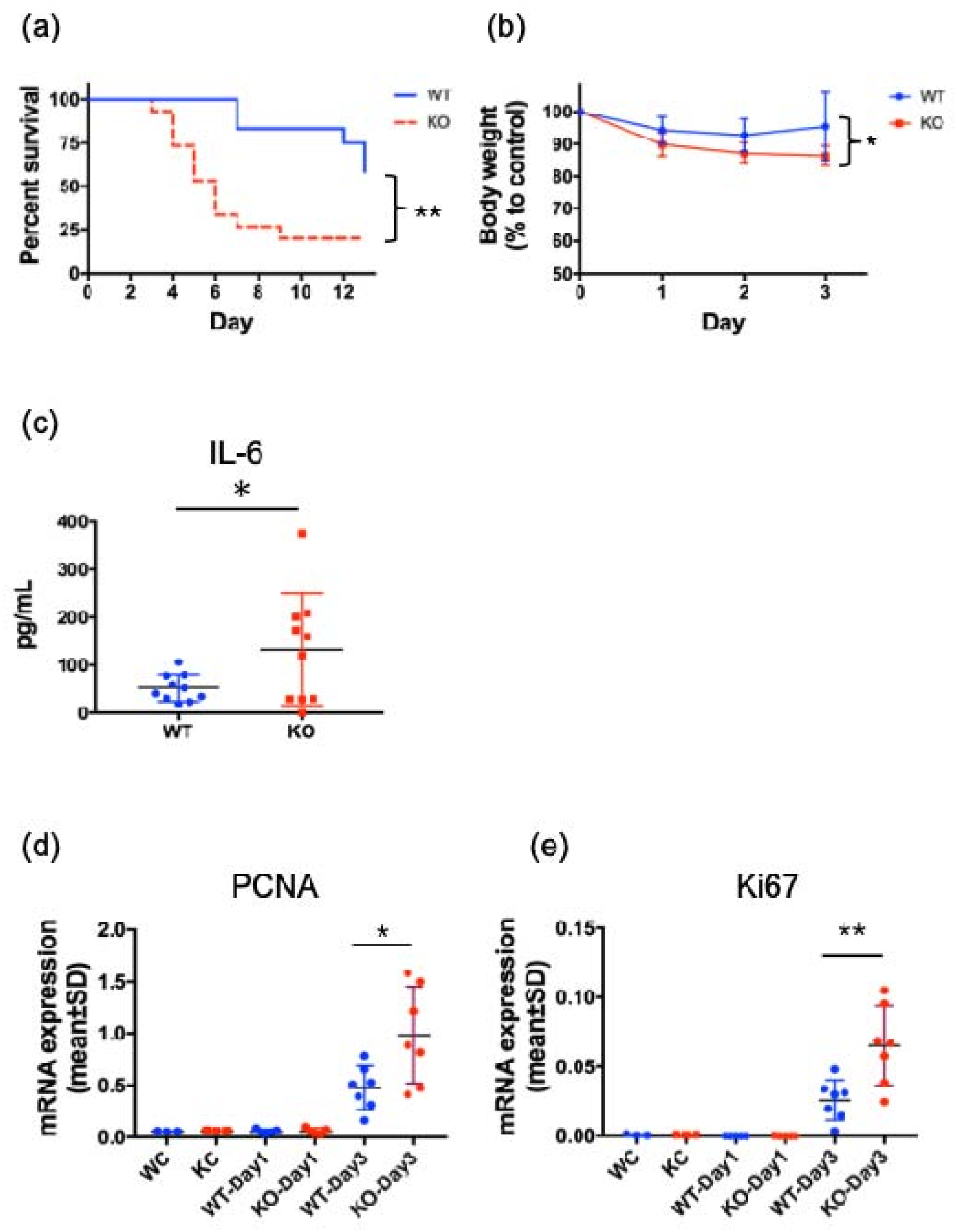
Increased susceptibility of AGPAT3 KO mice to CCl_4_-induced acute hepatitis. (a) Kaplan–Meier survival curves of WT and AGPAT3 KO mice following intraperitoneal administration of CCl_4_. The blue solid line and red dotted line represent WT and AGPAT3 KO mice, respectively (n=10 per group). (b) Changes in body weight over 3 days following intraperitoneal CCl_4_ administration in WT and AGPAT3 KO mice (n=6 per group). (c) Serum IL-6 level in WT and AGPAT3 KO mice at 24 h after CCl_4_ administration (n=10 per group). (d, e) mRNA expression of tissue repair-associated proliferation markers (d) PCNA and (e) Ki67 (n=3-7 per group). Statistical analyses were performed using the log-rank (Mantel–Cox) test (a), two-way repeated-measures ANOVA followed by Bonferroni’s multiple comparisons test (b), and an unpaired *t*-test (c), one-way repeated-measures ANOVA followed by Bonferroni’s multiple comparisons test (d, e). \**P* < 0.05, \*\**P* < 0.01.

### Changes in serum biochemical markers following CCl_4_ administration

To evaluate the time-course changes in CCl_4_-induced liver injury, serum alanine aminotransferase (ALT), aspartate aminotransferase (AST), and lactate dehydrogenase (LDH) levels were measured at 0, 5, 10, 18, and 24 h after CCl_4_ administration (Fig. 2a-c). Notably, only in AGPAT3 KO mice, serum ALT, AST, and LDH levels were increased 18 h after CCl_4_ administration. However, by 24 h, these levels had increased to comparable levels in both WT and AGPAT3 KO mice (Fig. 2a-c). These findings indicate that the onset of CCl_4_-induced liver injury is accelerated in AGPAT3 KO mice compared with WT mice.

**Fig. 2.**
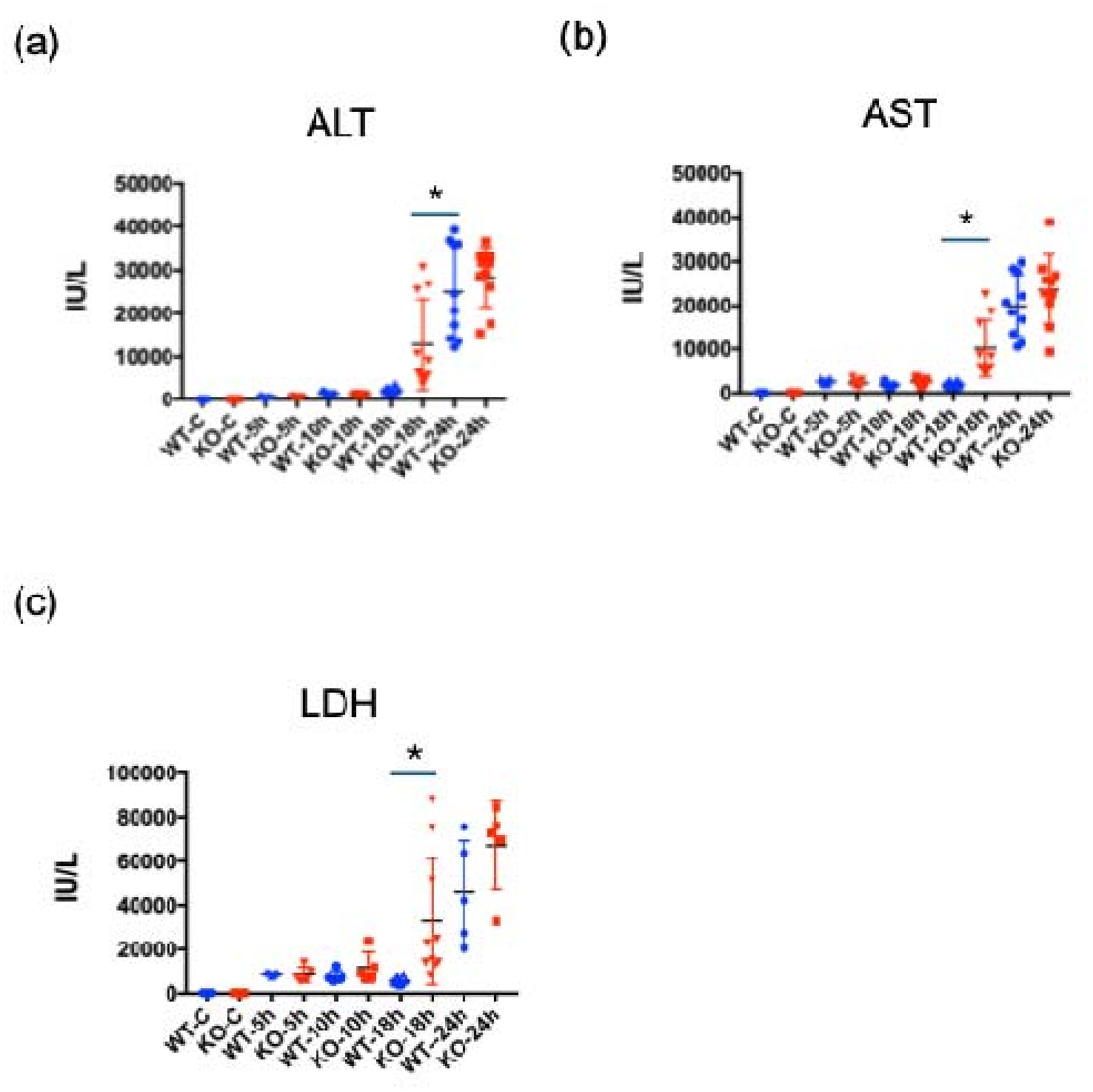
Time-course changes in serum biochemical markers associated with liver injury following CCl_4_ administration. Serum levels of (a) alanine aminotransferase (ALT), (b) aspartate aminotransferase (AST), and (c) lactate dehydrogenase (LDH) measured at 0, 5, 10, 18, and 24 h after administration of CCl_4_ (n=3-10 per group). Statistical analyses were performed using one-way repeated-measures ANOVA followed by Bonferroni’s multiple comparisons test (a, b, and c). \**P* < 0.05.

### More severe hepatic dysfunction and increased lipid peroxidation in AGPAT3 KO mice after CCl_4_ administration

Based on the time-course analysis of serum ALT, AST, and LDH levels (Fig. 2), we focused on the 18 h time point, at which clear differences in liver injury markers were observed between WT and AGPAT3 KO mice. To further evaluate hepatic dysfunction and metabolic alterations, serum bilirubin and glucose levels were measured at 18 h after CCl_4_ administration. Serum total, direct, and indirect bilirubin levels were significantly higher in AGPAT3 KO mice than in WT mice, whereas serum glucose levels were significantly lower in AGPAT3 KO mice (Fig. 3a–d). We next assessed hepatic lipid peroxidation by Western blot analysis of 4-hydroxynonenal (4-HNE)-modified proteins. The levels of 4-HNE-modified proteins were higher in AGPAT3 KO mice than in WT mice (Fig. 3e). Together, these findings strengthen the evidence that the AGPAT3 KO mice are more susceptible to CCl_4_-induced liver injury.

**Fig. 3.**
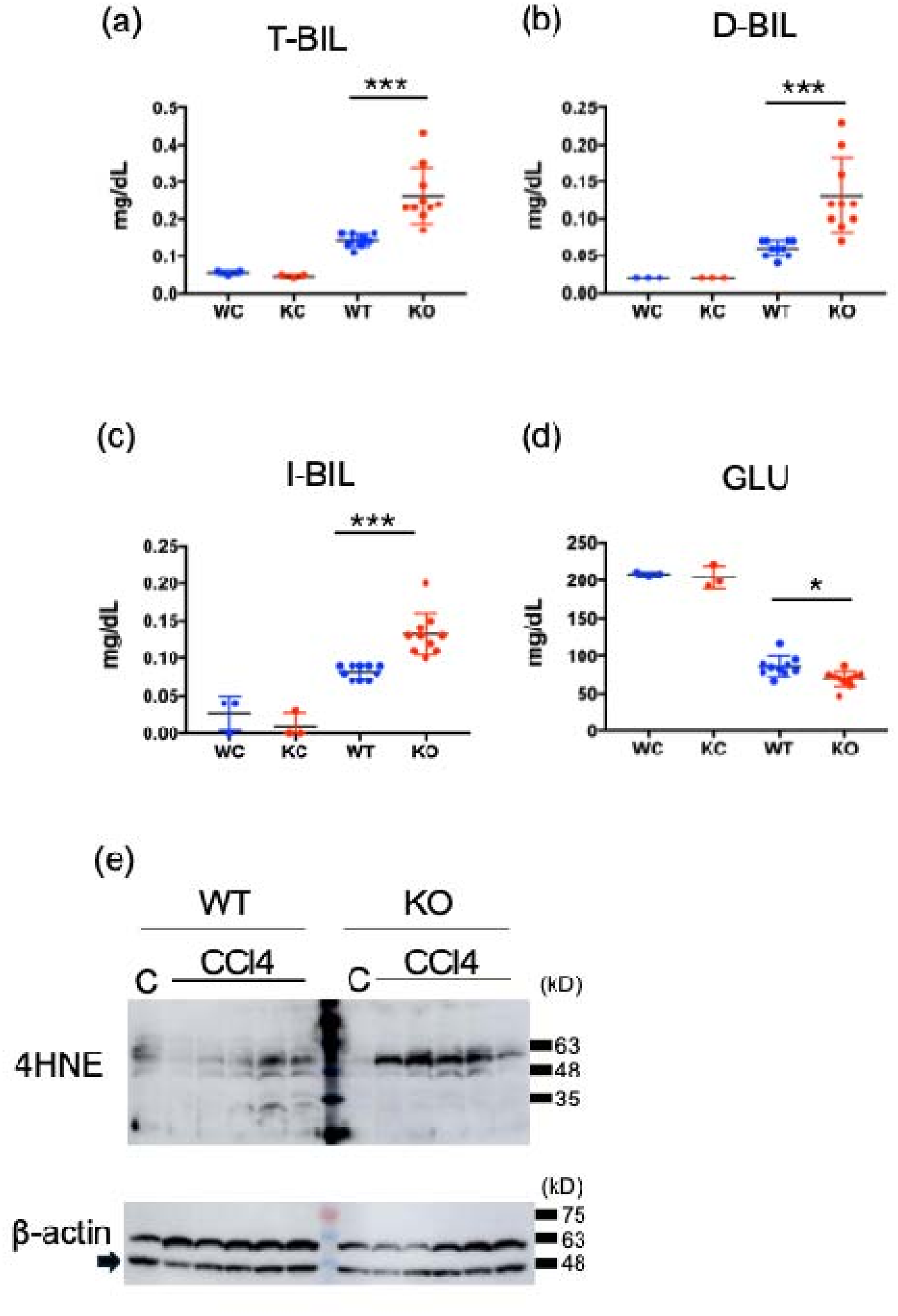
Serum biochemical parameters reflecting bilirubin and glucose metabolism and hepatic lipid peroxidation 18 h after CCl_4_ administration. Serum levels of (a) total bilirubin (T-BIL), (b) direct bilirubin (D-BIL), (c) indirect bilirubin (I-BIL), and (d) glucose (GLU) (n=3-10 per group). (e) A Western blot image of 4-hydroxynonenal (4-HNE) protein adducts in liver tissue. Statistical analyses were performed using one-way repeated-measures ANOVA followed by Bonferroni’s multiple comparisons test (a, b, and c). \**P* < 0.05, *** *P* < 0.001.

**Fig. 4.**
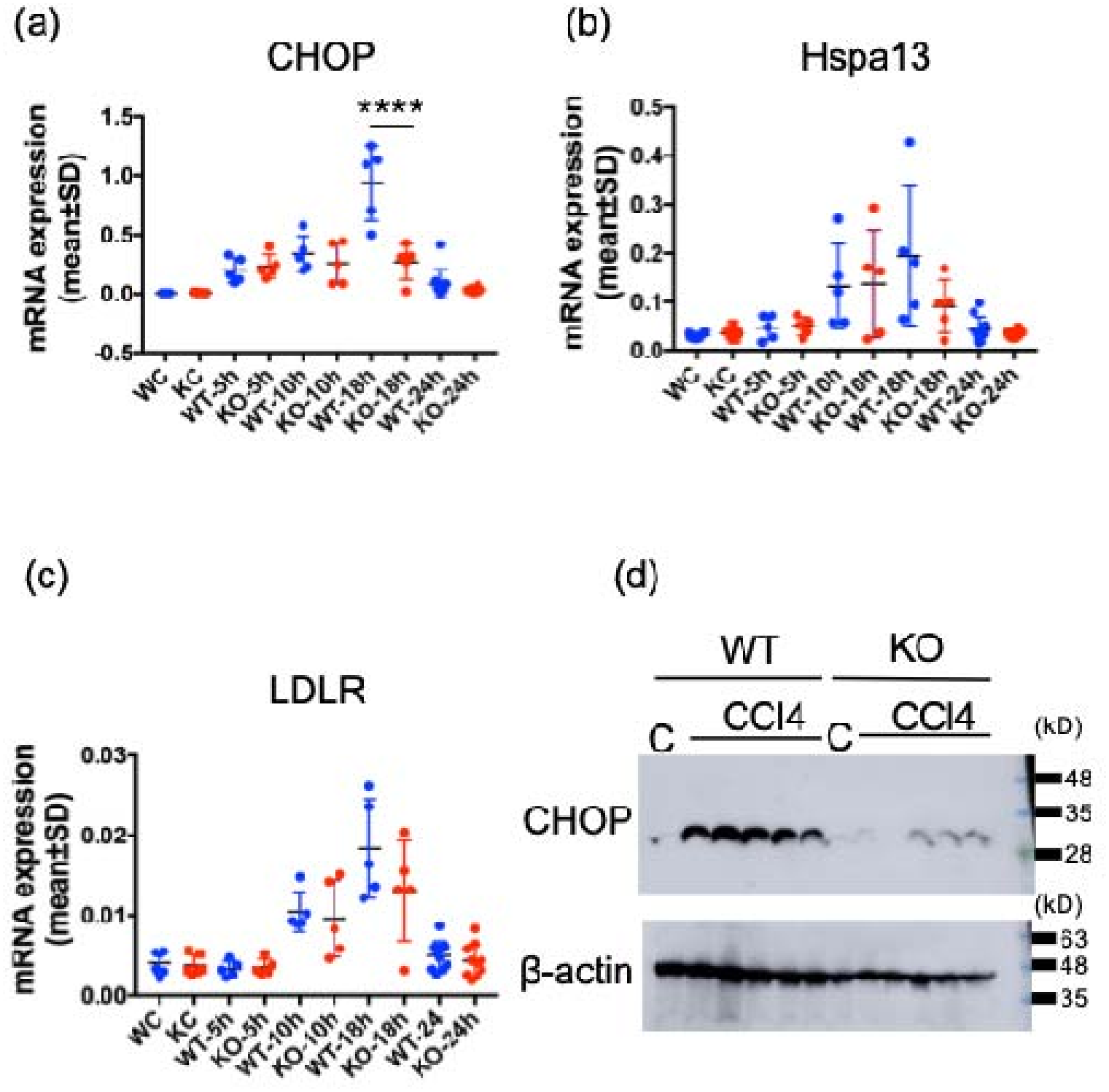
Time-course changes in hepatic mRNA expression of genes associated with ER stress responses and cholesterol homeostasis. Hepatic mRNA expression levels of (a) C/EBP homologous protein (CHOP), (b) heat shock protein family A (Hsp70) member 13 (Hspa13), and (c) low-density lipoprotein receptor (LDLR) at 0, 5, 10, 18, and 24 h after administration (n=3-10 per group). (d) A Western blot image of CHOP in liver tissue at 18 h after administration of CCl_4_. C: CCl_4_-untreated control. Statistical analyses were performed using one-way repeated-measures ANOVA followed by Bonferroni’s multiple comparisons test. **** *P* < 0.0001.

### Impaired CHOP mRNA induction in AGPAT3 KO mice following CCl_4_ administration

To further characterize the cellular stress responses associated with CCl_4_-induced liver injury, we next examined the time-course changes in hepatic mRNA expression of CHOP, Hspa13, and LDLR following CCl_4_ administration. CHOP mRNA expression was markedly induced at 18 h in WT mice, whereas this induction was not observed in AGPAT3 KO mice (Fig. 4a). In contrast, no significant differences in Hspa13 or LDLR mRNA expression were observed between WT and AGPAT3 KO mice (Fig. 4b, c). Consistent with the mRNA expression data, Western blot analysis confirmed that CHOP protein induction was also impaired in AGPAT3 KO mice (Fig. 4d). Together, these findings indicate that CCl_4_-induced CHOP expression is impaired in AGPAT3 KO mice at both the transcriptional and protein levels.

### Increased TUNEL positivity in AGPAT3 KO mice following CCl_4_ administration

To further assess hepatocellular injury and cell death following CCl_4_ administration, we performed hematoxylin and eosin (H&E) staining and terminal deoxynucleotidyl transferase dUTP nick-end labeling (TUNEL) staining of liver sections at 18 h after CCl_4_ administration. Histological examination of H&E-stained liver sections revealed no consistent differences between WT and AGPAT3 KO mice, although marked histological abnormalities were observed in one AGPAT3 KO mouse (Fig. 5a). In contrast, TUNEL-positive cells were observed in AGPAT3 KO mice but were rarely detected in WT mice (Fig. 5b). Quantitative analysis revealed a significantly higher percentage of TUNEL-positive cells in AGPAT3 KO mice than in WT mice (Fig. 5c). It was consistent with the earlier elevation of serum liver injury markers (Fig. 2).

**Fig. 5.**
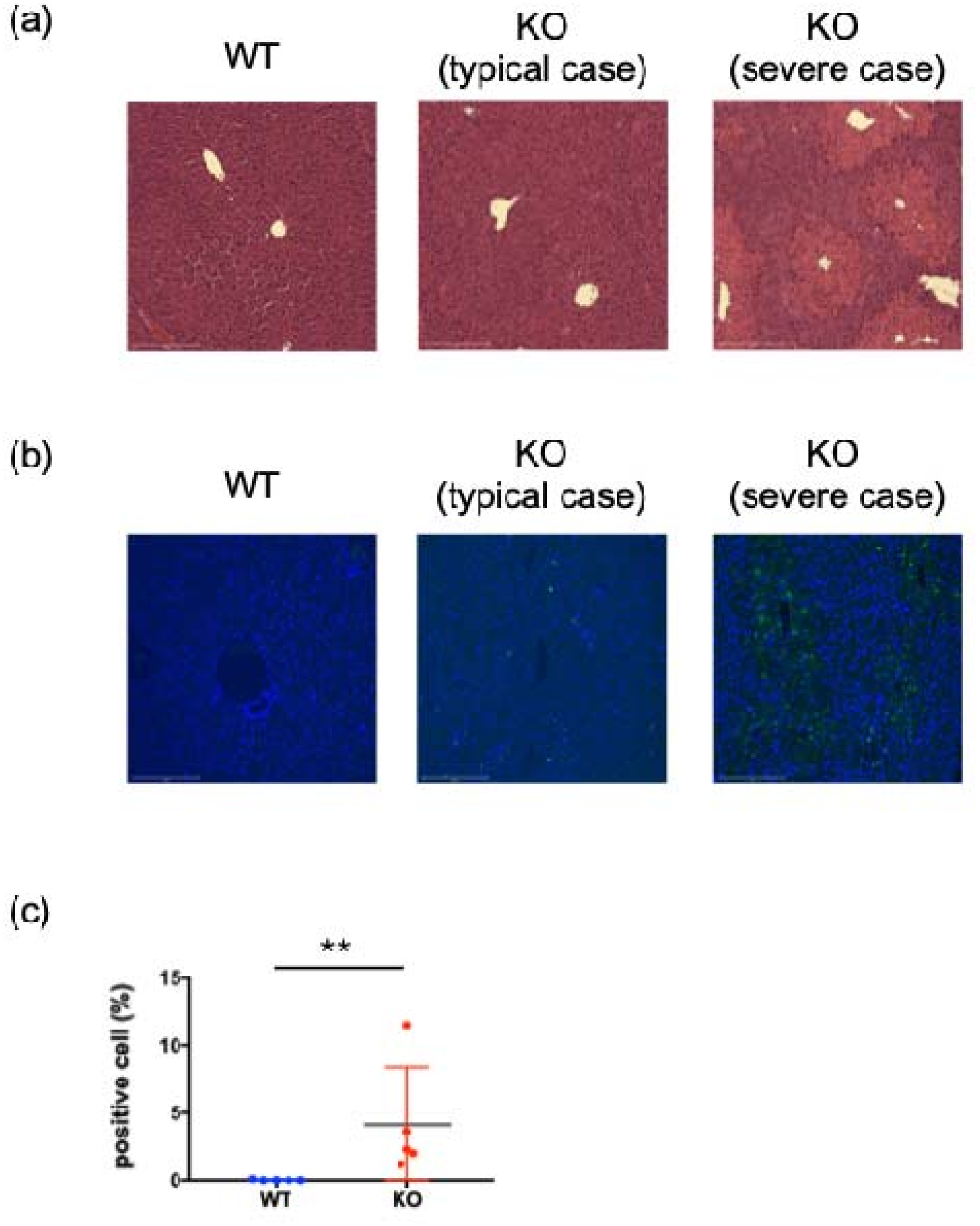
Histopathological evaluation of liver injury and cell death at 18 h after administration. Representative images of (a) hematoxylin and eosin (H&E) staining and (b) terminal deoxynucleotidyl transferase dUTP nick-end labeling (TUNEL) staining in liver sections collected at 18 h after administration of CCl_4_. KO (left), typical case in KO mice; KO (right), severe case in KO mice (one of five KO mice). Scale bar = 275µm (c) Quantification of TUNEL-positive cells (n=5 per group). Statistical analyses were performed using the Mann–Whitney U test or the Kruskal–Wallis test followed by Dunn’s multiple comparison test (c). \*\**P* < 0.01

### Increased renal NGAL expression and impaired CHOP induction in AGPAT3 KO mice following CCl_4_ administration

To determine whether the effects of CCl_4_ administration extend beyond the liver, we next examined renal injury and CHOP expression in the kidneys of the same animals. Renal mRNA expression of neutrophil gelatinase-associated lipocalin (NGAL), a marker of kidney injury, began to increase at 10 h, reached its peak at 18 h, and subsequently declined by 24 h in WT mice (Fig. 6a). In contrast, NGAL mRNA expression increased markedly at 10 h in AGPAT3 KO mice and remained elevated even at 24 h (Fig. 6a). We also examined renal CHOP expression and found that CHOP mRNA induced markedly at 10 h in WT mice, whereas this induction was less pronounced in AGPAT3 KO mice (Fig. 6b).

**Fig. 6.**
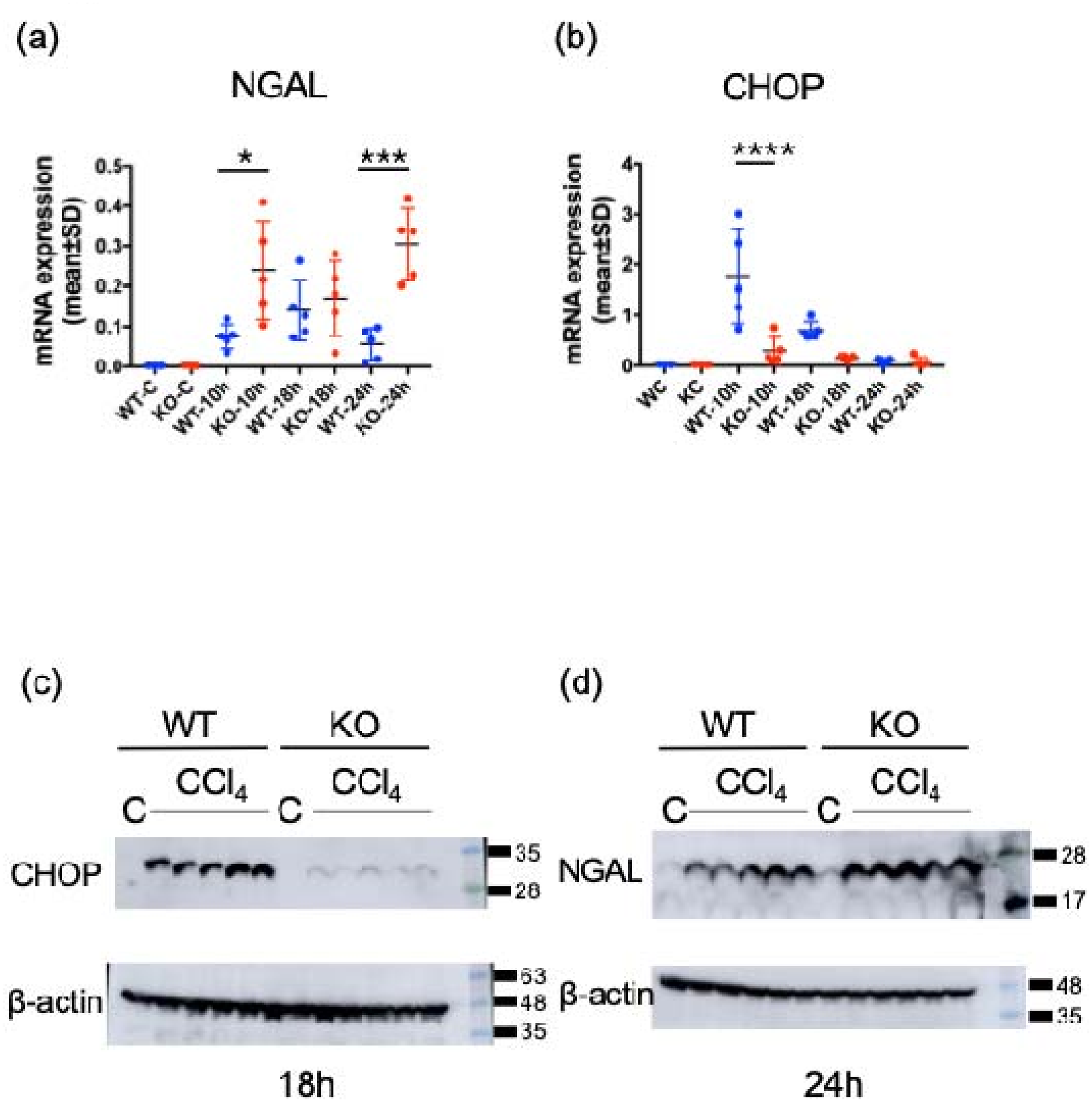
Time-course changes in renal mRNA and protein expression of kidney injury- and ER stress-related markers. Renal mRNA expression levels of (a) neutrophil gelatinase-associated lipocalin (NGAL) and (b) C/EBP homologous protein (CHOP) at 0, 5, 10, 18, and 24 h after administration (n=3-5 per group). (c) Western blot image of C/EBP homologous protein (CHOP) in kidney tissues collected at 18 h and (d) Western blot image of neutrophil gelatinase-associated lipocalin (NGAL) at 24 h after administration of CCl_4_. C: CCl_4_-untreated control. Statistical analyses were performed using one-way repeated-measures ANOVA followed by Bonferroni’s multiple comparisons test (a and b). \**P* < 0.05, \*\*\**P* < 0.001, **** *P* < 0.0001.

We further assessed renal CHOP and NGAL expression at the protein level following CCl administration. CHOP protein expression at 18 h was higher in WT mice than in AGPAT3 KO mice (Fig. 6c). In contrast, NGAL expression was detected at 24 h and was higher in AGPAT3 KO mice than in WT mice (Fig. 6d). Taken together, these findings suggest that AGPAT3 KO mice exhibit attenuated CHOP expression at 18 h and increased renal NGAL expression at 24 h following CCl_4_ administration.

## Discussion

In the present study, we demonstrate that AGPAT3 deficiency increases susceptibility to CCl_4_-induced acute liver injury. Compared with WT mice, AGPAT3 KO mice exhibited increased mortality, accelerated hepatocellular injury, and enhanced hepatic lipid peroxidation following CCl_4_ administration. Notably, despite the greater severity of liver injury, CCl_4_-induced CHOP expression was markedly attenuated in AGPAT3 KO mice. A similar attenuation of CHOP induction was also observed in the kidney, accompanied by increased expression of the renal injury marker NGAL. Together, these findings suggest that AGPAT3 influences both susceptibility to toxic injury and the associated cellular stress responses.

A prominent feature of CCl_4_-induced liver injury in AGPAT3 KO mice was its accelerated progression. Serum ALT, AST, and LDH levels were markedly elevated in AGPAT3 KO mice at 18 h after CCl_4_ administration, whereas comparable elevations were not observed in WT mice until 24 h. The earlier increase in these markers was accompanied by elevated serum bilirubin levels and reduced blood glucose concentrations, suggesting more pronounced disturbances in hepatic function and metabolic homeostasis during the early phase of injury. Consistent with these biochemical findings, the number of TUNEL-positive cells increased in the liver of AGPAT3 KO mice at 18 h, although genotype-dependent differences were less apparent on hematoxylin and eosin staining. Although it remains unclear whether AGPAT3 deficiency affects the metabolic activation of CCl_4_, these findings suggest that AGPAT3 plays a protective role against hepatocellular injury during the early phase of CCl_4_ intoxication. Lipid peroxidation is a major mechanism underlying CCl_4_-induced hepatotoxicity [1]. Hepatic levels of 4-hydroxynonenal (4-HNE), a marker of lipid peroxidation, were markedly increased in AGPAT3 KO mice. 4-HNE is a reactive aldehyde generated during lipid peroxidation that can modify cellular proteins and contribute to oxidative stress-associated cellular dysfunction and death [17]. Thus, increased 4-HNE accumulation suggests that enhanced oxidative damage may contribute to the greater susceptibility of AGPAT3 KO mice to liver injury. Previous studies have demonstrated that AGPAT3 deficiency reduces docosahexaenoic acid (DHA)-containing phospholipids and increases arachidonic acid (ARA)-containing phospholipids in the liver [14]. In a distinct model of chemically induced liver injury, liver-specific LPCAT3 deficiency has been reported to reduce ARA-containing phospholipids and attenuate acetaminophen-induced acute liver injury, accompanied by reduced accumulation of lipid peroxidation products and oxidized phospholipids[18].

These findings raise the possibility that phospholipid fatty acid composition influences susceptibility to chemically induced liver injury. However, the contribution of specific phospholipid species, including ARA-containing phospholipids, to the exacerbation of CCl_4_-induced liver injury in AGPAT3 KO mice remains to be determined.

An unexpected finding of this study was the markedly attenuated induction of CHOP at both the mRNA and protein levels in AGPAT3 KO mice, despite exacerbated hepatocellular injury. CHOP is a stress-inducible transcription factor that has been implicated in endoplasmic reticulum (ER) stress-related apoptosis[19] [20]. However, its contribution to tissue injury depends on the nature of the stress stimulus and the cellular context. Indeed, Campos et al.[21] reported that CHOP was induced following CCl_4_ administration but was not essential for the development of hepatotoxicity.

Interestingly, Masuda et al. [22] previously demonstrated that AGPAT3 knockdown attenuated CHOP induction in vascular smooth muscle cells exposed to saturated fatty acid-induced lipotoxic stress. Our findings extend this observation to an in vivo model of acute chemically induced liver injury, suggesting that the relationship between AGPAT3 and CHOP induction may be shared across distinct cell types and stress conditions.

The attenuated CHOP induction associated with AGPAT3 deficiency was not restricted to the liver but was also observed in the kidney. Following CCl_4_ administration, AGPAT3 KO mice exhibited earlier induction of NGAL mRNA and increased NGAL protein levels in the kidney. Given that NGAL is an early biomarker of acute kidney injury [23], these observations suggest an enhanced renal injury response despite markedly attenuated CHOP induction. The similar pattern of CHOP induction and injury-associated responses in the liver and kidney further supports the notion that AGPAT3 influences cellular stress responses across different tissues. In addition, DHA-containing phospholipids were also reduced in the kidneys of AGPAT3 KO mice (data not shown).

Previous studies have demonstrated that alterations in membrane lipid composition can influence cellular stress responses, including ER stress signaling [15]. In addition, lipid metabolism and ER homeostasis are closely interconnected [20]. These findings provide a broader biological context for the altered CHOP responses observed in AGPAT3-deficient mice.

In conclusion, the present study demonstrates that AGPAT3 deficiency is associated with accelerated CCl_4_-induced liver injury, enhanced hepatic lipid peroxidation, and markedly attenuated CHOP induction in both the liver and the kidney. These findings extend the pathophysiological significance of AGPAT3 beyond its established role in phospholipid metabolism and suggest that AGPAT3 deficiency is associated with altered responses to chemically induced tissue injury. In particular, the dissociation between CHOP induction and the severity of liver injury represents a notable feature of the AGPAT3-deficient phenotype under acute toxic stress.

## Acknowledgments

We thank Takafumi Sato (Kitasato University) for technical assistance with mouse rederivation and the staff of the animal facility at Kitasato University for their assistance with animal care and maintenance.

## Data availability

The original contributions presented in the study are included in the article. Further inquiries can be directed to the corresponding authors.

## Author Contribution

**Yoshiko Iizuka** conceived, designed, and supervised the project, performed the experiments, interpreted the data, and drafted the manuscript

**Toshihide Matsumoto** prepared paraffin sections for TUNEL staining, evaluated histopathological findings, and interpreted the data

**Yoshifumi Kurosaki** established the experimental conditions for renal analyses and contributed to the interpretation of the findings

**Shu Yasuda and Hirotaka Imai** contributed their expertise in lipid peroxidation to the interpretation of the experimental findings and provided scientific input during discussions of the study

**Fumiaki Kojima** contributed to experimental discussions and provided input on the manuscript structure and critically revised the manuscript. All authors critically reviewed and revised the manuscript for important intellectual content, approved the final version of the manuscript for publication, and agreed to be accountable for all aspects of the work, ensuring that questions related to the accuracy or integrity of any part of the work are appropriately investigated and resolved.

